# The stable pain-relieving synthetic peptide ModEnk2 is an opioid receptor agonist that does not cause harmful effects typical for morphine and related drugs

**DOI:** 10.64898/2026.12.25.776495

**Authors:** Ekaterina S. Kropotova, Irina S. Ivleva, Marina N. Karpenko, Mark I. Mosevitsky

**Affiliations:** Branch of Petersburg Nuclear Physics Institute named by B.P. Konstantinov of National Research Center “Kurchatov Institute”-Institute of Macromolecular Compounds, V. O. Bolshoy pr. 31, St. Petersburg, 199004, Russia; Pavlov’s Department of Physiology, Institute of Experimental Medicine, Acad. Pavlov Street 12, St. Petersburg, 197022, Russia

**Keywords:** Pain, Synthetic analgesic peptide ModEnk2, Opioid receptor antagonists, Opioid receptors, Opioids, Tests for negative side effects

## Abstract

**Objective:** The effective painkillers morphine and related drugs that are opioid receptor agonists cause harmful side effects. Endogenous opioid peptides enkephalins, endomorphins, etc. are also effective painkillers, but they are rapidly destroyed in the brain environment and therefore cannot be used as a medicine. In our previous work, a modification of the endogenous analgesic neuropeptide enkephalin was developed (ModEnk2: βAla-Tyr-Gly-Gly-Phe-NH2). In an animal experiments (rats), after intranasal administration, ModEnk2 caused pain relief for an order of magnitude longer than enkephalin itself. The aim of this study was to demonstrate that ModEnk2 is an opioid receptor agonist and to determine whether ModEnk2 has harmful side effects.

**Method:** Male Wistar rats were used. Test “Tail flick” was used for finding an inhibitory effect of naloxone and naltrexone on the activity of ModEnk2. Y-maze preference test was used for measuring of ModEnk2 effect on rats working memory. Conditioned place preference test was used to assess addiction. Acute toxicity, respiratory depression, tolerance and constipation were also assessed. All substances were administered intranasally (IN).

**Results:** We show that the opioid receptor antagonists naloxone and naltrexone effectively suppress the analgesic activity of ModEnk2. This result shows that ModEnk2 is an agonist of opioid receptors. We also show that ModEnk2 does not cause harmful side effects typical for morphine and related drugs: memory impairment, respiratory disorders, constipation, tolerance, and high addictive potential.

**Conclusions:** From all of the above it follows that ModEnk2 has good prospects of becoming an effective, long-lasting and harmless pain-relieving medication.

## 1. Introduction

Activation of opioid receptors is an effective way of pain relief. Well-known ligands (agonists) of these receptors are morphine and similar drugs [1-3]. All they are very toxic [4]. There are endogenous neuropeptides: enkephalins, dynorphins, endomorphins, endorphins, which act as opioid agonists. These peptides are not toxic, but they are rapidly degraded by peptidases [5,6]. This loss is compensated by the constant synthesis of these peptides. In case of severe pain, the administration of these peptides from the outside is ineffective due to their rapid degradation in the brain environment. Therefore, they themselves cannot be used as medication.

Over the past 50 years, many efforts have been made to modify enkephalin in the direction of high stability in the brain environment. In the literature, biphalins, dimeric linear and ring analogs of enkephalin, are considered as the efficient enkephalin modifications [7]. However, none of these modifications has been accepted as a medicine, probably, due to the presence of toxic components [6].

We have designed a different version of enkephalin modification, a pentapeptide βAla-Tyr-Gly-Gly-Phe-NH_2_, named ModEnk2 [6]. When creating ModEnk2, we were based on our earlier discovery that the “unusual” amino acid β-alanine, placed at the peptide end, protects this end from the action of exopeptidases present in the brain [6,8]. In experiments on rats, ModEnk2, administered intranasally, provides effective and long-lasting analgesia. Meanwhile, it was not known how ModEnk2 implements its analgesic capabilities.

In this study, we show that ModEnk2 is an agonist of opioid receptors, like morphine and other drugs. However, there are no harmful side effects associated with these drugs when using ModEnk2.

## 2. Materials and methods

### 2.1 Materials

Naloxone and naltrexone were from Sigma-Aldrich. Peptide ModEnk2 (Purity >95 %, control by mass-spectrometry) was synthesized on our order by the company “Verta” (Saint-Petersburg, Russia).

### 2.2 Animals

Male Wistar rats (weighing 180–200 g) were obtained from the Rappolovo nursery (Leningrad Region, Russia). All procedures with rats were carried out according to institutional guidelines and in compliance with the National Institutes of Health (NIH) Guide for the Care and Use of Laboratory Animals and national laws (Russian Federation the Ministry of Health N498, December 27, 2018; Guidelines for accommodation and care of laboratory animals. Rules for keeping and care of farm animals, 2019) were approved by the Local Ethics Committee of the Institute of Experimental Medicine, which follows the NIH guidelines for care and use of animals (ethical number № 4/22, 2022).

### 2.3 “Tail flick” test

This test was carried out in exactly the same way as the previous one [6].

The animal selected to participate in the test was inserted into a plastic cylindrical tube with tail sticking out. At the proper time, a section of the tail part of the tail from the end to the middle was immersed in hot water (55.0 ± 0.5 °C). The pain sensitivity was measured by tail flick latency, which is defined as the time from the onset of heating till tail withdrawal. At first, tail flick latency was determined before starting the test (L0 sec). During an experiment, tail-flick latency (L1 sec) was determined at intervals. Analgesic efficiency (also referred to as “Maximum Possible Analgesia %”) of the peptide is characterized by the increase of tail flick latency. Formula for calculation:

“Maximum Possible Analgesia % = [(L1-L0)/ (L2-L0)]x100%.

L2 is the “cut off” time, that is, maximal duration of tail heating. In this study, in order to avoid damage to the tail tissues, L2 was 10 seconds.

### 2.4 Acute toxicity assay

Rats were intranasally administered with either 4 μM/kg (n = 5) or 80 μM/kg (n = 5) ModEnk2. These doses exceed the normal dose we have taken (0.4 μM (205 μg)/kg, ED95) 10 and 200 times, respectively. The number of deaths was counted at 24 hours and 48 hours after treatment.

### 2.5 Y-maze preference test

Working memory was measured using a Y-maze apparatus [9]. 10 rats received 30 μl of PBS (control) and 10 rats received ModEnk2 (0.4 μM/kg) intranasally once a day for 10 days. Testing was performed 60 min after the last administration. A rat was placed in the central area of Y-maze (120° angled, 10 cm width, 45 cm length, 30 cm wall height). The number and sequence of entries into the arms were recorded for 8 min with the video camera. The correct alternation was defined as the consecutive entry into three different arms without repeats. Working memory was calculated as a ratio number of correct alternations/number of total arm entries (%).

### 2.6 Respiratory Depression assay

The respiratory rate was assessed in awake rats lightly restrained in a well-ventilated 50 mL falcon tube with a darkened tip. Prior to the drug treatment, each animal was habituated in the tube for 30 min. The falcon tube was secured onto a stand facing lengthwise towards a video camera. Animals were randomly assigned to receive 0.4 μM/kg of ModEnk2 (n = 6) or saline (20 μl) (n = 6), both administered intranasally. After 20, 60 and 80 min after administration, the animals were recorded for 10 min to measure the breathing rate, and the average number of breaths per minute was calculated.

### 2.7 Constipation assay

The number and consistency of fecal boluses were recorded within 12 hours after administration of ModEnk2. This test was conducted in parallel with the previous one on the same animals.

### 2.8 Tolerance assay

Rats were intranasally injected with either 0.4 μM/kg ModEnk2 (n = 6) or a saline solution (20 μl) (n = 6) for 6 consecutive days. On day 7, ModEnk2 was administered intranasally to both groups at a dose of 0.4 μM/kg, and the antinociceptive effect in rats was evaluated in the “tail flick” test, as described above. The analgesic activity (“Maximum Possible Analgesia %”) was measured 20 and 80 min after ModEnk2 administration.

### 2.9 Conditioned place preference test

Two-compartment camera was used. The compartments differed by color of the walls and roughness of the floor. The experiments consisted of three stages: pre-exposure, conditioning and preference test [10,11]. During the pre-exposure stage, animals were placed in the camera with open doorway between the compartments and allowed to freely explore the compartments for 15 min. Here and below the animals were placed in the camera one by one.

The conditioning phase consisted of eight sessions (four days, twice a day) during which the doorway between compartments was closed. In four sessions, 8 animals received a 1-fold dose (0.4 μM/kg), and 8 animals received a 3-fold dose (1.2 μM/kg) of ModEnk2 intranasally. After each session, the animals were placed in one of the compartments (associated compartment) for 15 min. In the other four alternating sessions they received 30 μl PBS intranasally and placed in the other compartment (non-associated compartment) for 15 min.

The rats of control group (n = 9) received 30 μl of PBS four days (in all 8 sessions). After four sessions, the animals were placed in the associated compartment, and after other four alternating sessions, they were placed in non-associated compartment.

After the conditioning stage the preference test was performed, during which the rats were placed in the camera with open doorway between the compartments. The time spent by each animal in the compartments was recorded for 15 min. The preference score was calculated as the ratio of the time spent in the associated compartment to the total testing time in %. Addiction is present, if predominant stay in associated compartment was recorded (preference score above 50% by an amount exceeding the statistical error).

### 2.10 Statistics

Statistical analysis was conducted using Statistica 10.0 (StatSoft). The normality of the distribution was verified by the Shapiro-Wilk test. Data are expressed as Mean ± Standard Error of Mean (SEM). Statistical differences were tested with univariate analysis of variance followed by Tukey’s test (three groups) or t-test (two groups). Sample size was calculated for size effect 0.8. p < 0.05 was considered as a statistically significant value.

## 3. Results

### 3.1 ModEnk2 is an agonist of opioid receptors

To find out whether analgesic peptide ModEnk2 is agonist of opioid receptors, we have used naloxone and naltrexone, known as antagonists of the opioid receptors preventing the ligands (agonists) from activation of these receptors [12-14].

In our experiments on animals (rats) aimed at determining whether naloxone or naltrexone prevent the interaction of ModEnk2 with opioid receptors, a “Tail-click” test was used (see Materials and Methods).

In the basic experiment analgesia induced with ModEnk2 (0.4 μM/kg intranasally, the dose causing analgesia in at least 95% of the animals in the experiments) in the absence of an antagonist has been traced. In this experiment, ModEnk2 confirmed its high stability and analgesic efficacy (20 min: F_2, 15_ = 60.3, p = 0.001; 40 min: F_2, 15_ = 153.0, p = 0.000; 80 min: F_2, 15_ = 234.1, p = 0.000; 100 min: F_2, 15_ = 88.4, p = 0.000; 120 min: F_2, 15_ = 43.3, p = 0.001) (Fig. 1, Graph I).

**Fig. 1.**
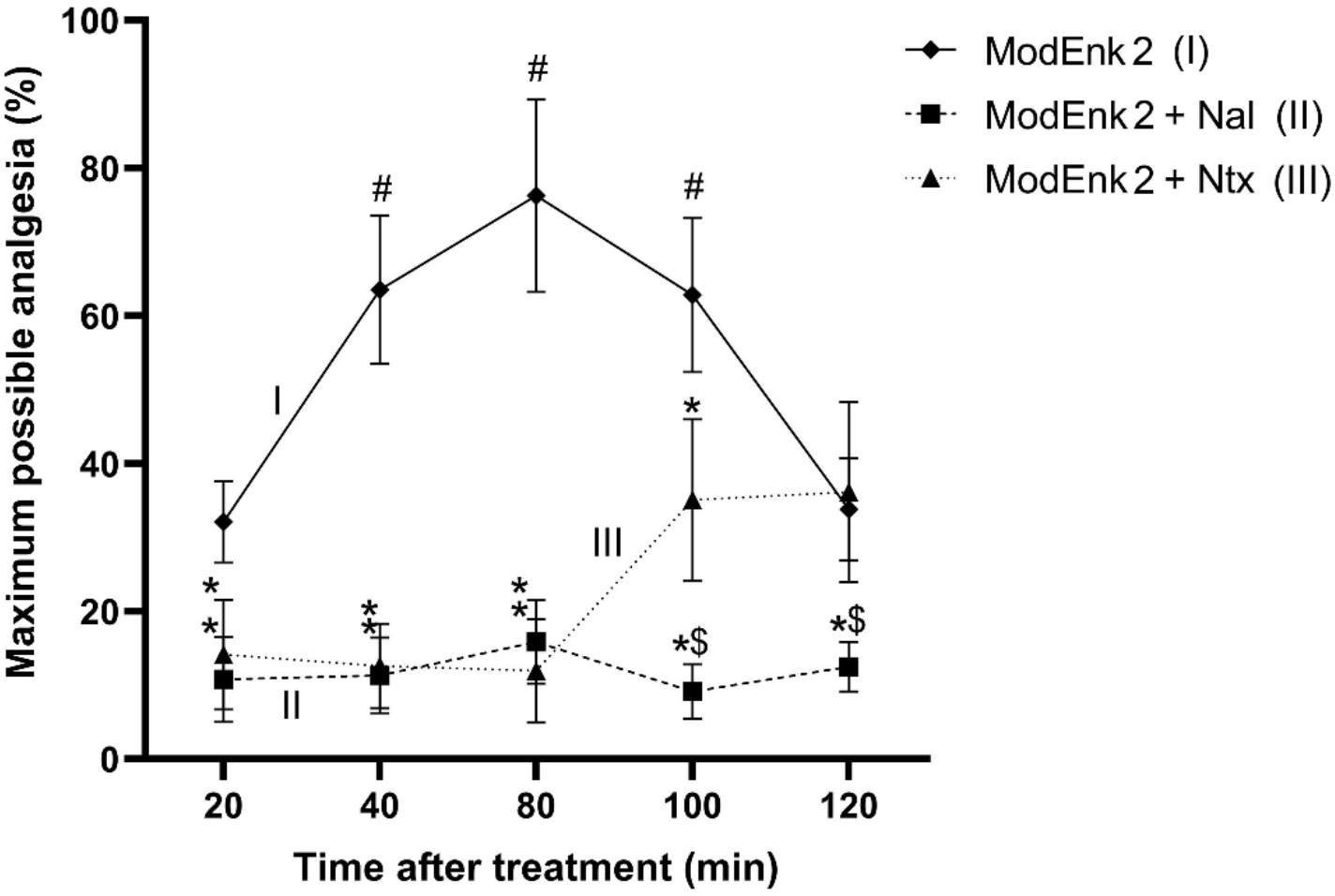
Efficient inhibition of ModEnk2 analgesic activity by opioid receptor antagonists naloxone (Nal) and naltrexone (Ntx). The data is presented as the mean ± error of the mean, n = 10 - 12, ANOVA and Turkey’s post hoc, * p < 0.01 comparison to ModEnk group. $ p < 0.05 comparison to ModEnk + 1.0 mg/kg Ntx. # p < 0.05 comparison to 20 min point, ModEnk group.

In experiments involving antagonists, naloxone or naltrexone (1 mg/kg, intranasally) was administered 10 minutes before the intranasal administration of ModEnk2 (0.4 μM/kg). The results obtained show that both naloxone and naltrexone strongly suppress the analgesic activity of ModEnk2 for, at least, 80 min (Fig. 1, Graphs II and III).

Thus, the ModEnk2 peptide realizes its analgesic ability as an agonist of opioid receptors. Previously, similar results were obtained for morphine and other drugs [1,2]. The harmful side effects are well known consequences of these drugs use. Therefore, we studied the question of whether the use of ModEnk2 causes similar effects (see also [6]).

### 3.2 ModEnk2 does not cause acute toxicity

To test acute toxicity, we increased the dose of ModEnk2 from 0.4 μM/kg to 4 μM/kg in one group and to 80 μM/kg in the other group of rats, and monitored the animals for 48 h. Rats treated with these doses showed no signs of abnormal behavior (e.g., hyperactivity or depression). We also did not observe any changes in the food and water consumption of these rats. We did not observe animal deaths during the observation period.

### 3.3 ModEnk2 does not impair working memory

We explored the influence of ModEnk2 on the working memory using Y-maze preference test (see Materials and Methods). In contrast to the data on morphine [15], the data presented in Fig. 2A show the absence of a negative effect of ModEnk2 on working memory (t = 1.569, df = 18, p = 0.134).

**Fig. 2.**
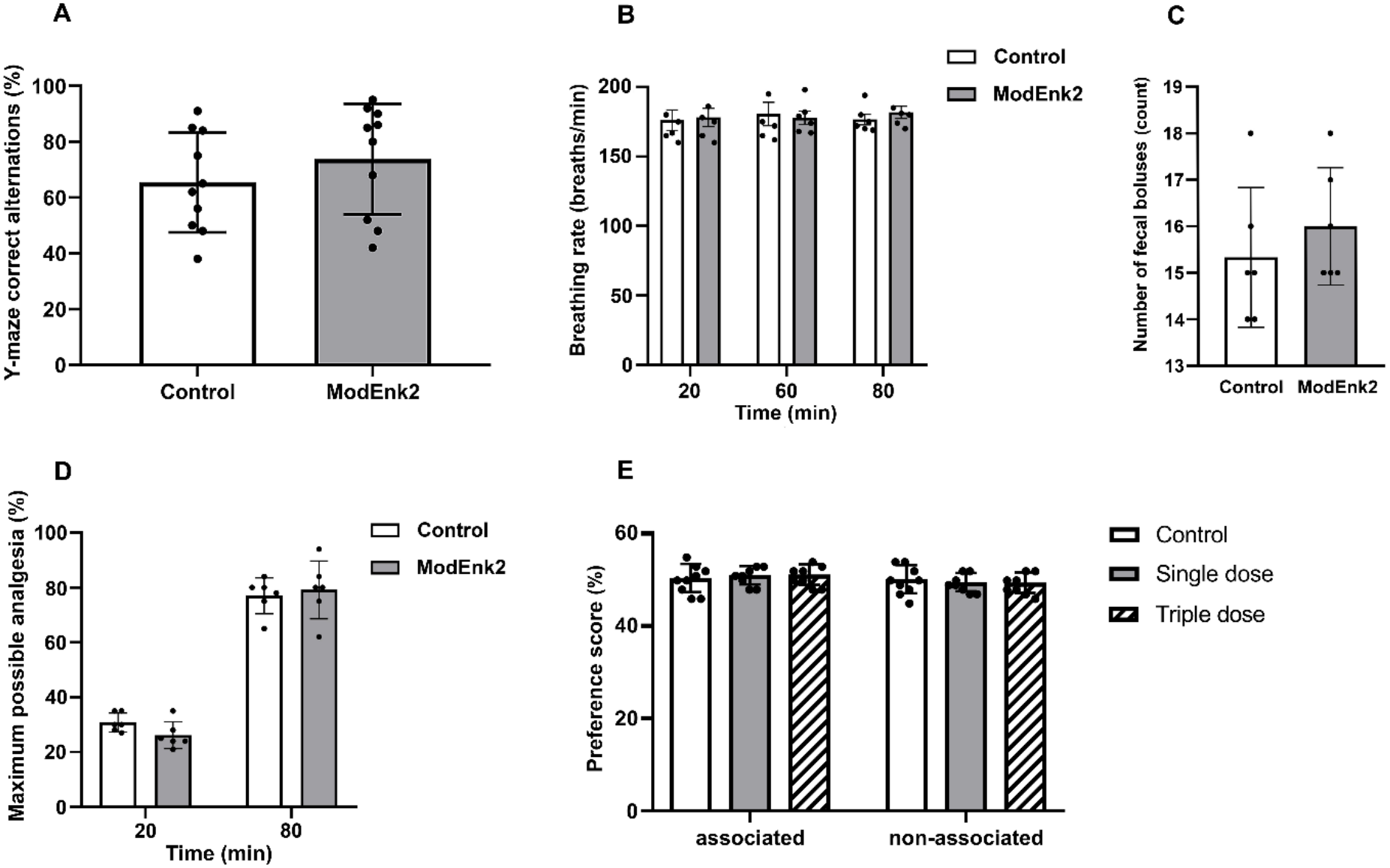
Testing of the opioid peptide ModEnk2 for side effects characteristic of drugs. A Working memory determined as a share of the correct alterations (%) in the Y-maze test. Black spots show the data for individual animals. The data are presented as the mean ± error of the mean, n = 10 for each group. B The test on respiration abnormalities. The number of breaths per minute at 20, 60, 80 minutes after ModEnk2 administration (0.4 μM/kg). The data are presented as the mean ± error of the mean, n = 6, t-test for each time point. C The test on the number of fecal boluses within 12 hours after ModEnk2 administration (0.4 μM/kg). The data are presented as the mean ± error of the mean, n = 6, t-test for each time point. D The test on tolerance. Characterizing tolerance Maximum possible analgesia (%) on the 7-th day after intranasal administration of 0.4 μM/kg ModEnk2 for 6 previous days (see Methods). The data are presented as the mean ± error of the mean, n = 6, t-test for each time point. E The duration of the animals (rats) stay in the associated and non-associated compartment in the drug (ModEnk2) addiction test (conditioned place preference test). Black spots show the data for individual animals. The data is presented as the mean ± error of the mean, t-test for two groups or ANOVA in other cases.

### 3.4 ModEnk2 does not cause respiratory depression

The data presented in Fig. 2B show the absence of respiratory depression at time points 20, 60 and 80 minutes after ModEnk2 administration (time factor: F_2, 20_ = 0.272, p = 0.765; treated factor: F_1, 20_ = 0.038, p = 0,850; interaction time factor and treated factor: F_2, 20_ = 0.700, p = 0.508) (see Materials and Methods).

### 3.5 ModEnk2 does not cause constipation

Constipation is another adverse effect that complicates the use of opioids as analgesics [16,17]. The data presented in Fig. 2C show that the number of fecal granules after the introduction of ModEnk2 was the same as in the control group (t = 0.830, df = 10, p = 0.426) (see Materials and Methods).

The mass of fecal pellets after ModEnk2 administration was also the same as in the control group (data not shown).

These results indicate that ModEnk2 administration does not cause constipation in rats.

### 3.6 ModEnk2 does not induce tolerance

Chronic administration of drugs leads to a gradual loss of its analgesic efficacy (tolerance) [18]. As shown in Fig. 2D the antinociceptive efficiency of ModEnk2 (dose 0.4 μM (205 μg)/kg) on the 7th day of daily ModEnk2 administration was the same as that in the control group at 20 min (t = 1.918, df = 10, p = 0.084) and 80 min (t = 0.427, df = 10, p =0.678) after administration. (see Materials and Methods). Therefore, using ModEnk2 does not lead to tolerance.

### 3.7 Test on ModEnk2 addiction potential

Tolerance, dopamine release (euphoria), and some other induced by drugs effects are the cause of addiction [18-20].

To find out whether addiction is characteristic for ModEnk2, we used Conditioned place preference test (see Materials and Methods). The data presented in Fig. 2E show the absence of predominance of animal stay in the associated compartment (location factor: F_1,4_ = 0.151, p = 0.717; dose factor: F_2,8_ = 0.000, p > 0.999; interaction location factor and dose factor: F_2,8_ = 0.026, p = 0.974). This result shows that ModEnk2, does not cause addiction (dependence).

## 4. Discussion

Morphine and other drugs remain the most commonly prescribed medicines to relieve severe pain or chronic pain that cannot be controlled with other medications.

However, the use of drugs causes side effects manifested in acute toxicities, mental disorders [21], respiration abnormalities [22], addiction [23] and other disorders [4, 20,24-26]. Therefore, the creation of new, also activating opioid receptors, but harmless painkillers is extremely in demand.

Peptide ModEnk2 was designed by us as a stable (protected from exopeptidases present in the brain) modification of the endogenous opioid peptide enkephalin (see Introduction and [6]).

Experiments with the opioid receptor antagonists naloxone and naltrexone (Fig. 1) showed that ModEnk2 similarly to drugs causes pain relief as an agonist of opioid receptors. Therefore, it was important to make sure that ModEnk2 is harmless.

We have described tests with ModEnk2 for the presence of harmful side effects characteristic of opioid drugs. There were no signs of acute toxicity, mental disorders, central respiratory depression, addiction and other harmful phenomena caused by opioid drugs.

We claim that prolonged analgesia is the only consequence of an intranasal injection of ModEnk2 into the brain. The mechanism of analgesia is to activate opioid receptors by ModEnk2 without damaging the receptors and without interacting with other targets.

The question arises whether all of the above is applicable to humans. In this regard, it should be noted that in mammals, the systems of endogenous opioid anesthetic peptides are identical or very similar. In particular, enkephalin is present in both rats and humans. Our experiments with rats have shown that ModEnk2, being a modified form of enkephalin, retains the ability of enkephalin to activate opioid receptors. There is every reason to believe that in humans ModEnk2 also activates opioid receptors and will serve as an effective long-acting opioid analgesic.

An important positive property of ModEnk2 is its small size (five amino acids). It has only two internal bonds available to endopeptidase active in the extracellular environment of the brain [8].

## 5. Conclusions

The short synthetic peptide ModEnk2, which causes prolonged analgesia when administered intranasally to experimental animals (rats), acts as an agonist of opioid receptors, but it does not cause harmful side effects characteristic of drugs.

Due to its long-term effectiveness and harmlessness, ModEnk2 has the prospect of replacing morphine and similar drugs for analgesia purposes.

## Acknowledgments

We are grateful to I. Belozertseva and S. Pchelina for valuable help, to A. Timkovsky and Yu. Skorik for assistance.

## Conflict of interest statement

The authors declare that they have no conflicts of interest

## Data availability statement

The data that support the findings of this study are available from the corresponding author upon reasonable request

## Funding information

This research did not receive any specific grant from funding agencies in the public, commercial, or not-for-profit sectors.

## CRediT authorship contribution statement

**Mark I. Mosevitsky:** supervision, conceptualization, writing—original draft preparation **Ekaterina S. Kropotova:** investigation, resources, visualization, writing—original draft preparation **Irina S Ivleva:** investigation, visualization and statistic **Marina N. Karpenko:** project administration, methodology, resources, validation, writing—original draft preparation. All authors edited and revised the manuscript, and approved the final version of the manuscript.

## Notes

### Competing Interest Statement

The authors have declared no competing interest.

